# The meristem niche of clonal plantlets in the Mother of Thousands (*Kalanchoe daigremontiana*) and the synergy of *WUS* and *WOX11* orthologs therein

**DOI:** 10.64898/2026.12.21.775847

**Authors:** Haoyang Xin, Sungkyu Park, Joshua C. Wood, John P. Hamilton, C. Robin Buell, Chenxin Li

## Abstract

While plant cells are totipotent, they rarely spontaneously regenerate into a whole organism. Some species in the *Kalanchoe* genus, such as the Mother of Thousands (*K. daigremontiana*), spontaneously develop clonal plantlets at crenulations along leaf edges. Each plantlet develops from a meristem niche within a crenulation. We sequenced and assembled a chromosome-scale, haplotyped-phased genome for *K. daigremontiana*. We performed single cell RNA sequencing (scRNA-seq) on immature leaves to capture the early development of plantlets. We identified cells corresponding to the meristem niche, which expressed *SHOOT MERISTEMLESS* (*KdSTM*) and *WUSCHEL* (*KdWUS*), as well as lateral root/regeneration marker *WUSCHEL-RELATED HOMEOBOX 11* (*KdWOX11*). RNA fluorescent *in situ* hybridization (RNA-FISH) revealed that *KdSTM* mRNA was expressed throughout the meristem niche, whereas *KdWUS* mRNA was restricted to the center of *KdSTM* expression domain. *KdWOX11* mRNA was detected at the periphery of the meristem niche, adjacent to maternal tissues. The expression domains of *KdSTM*, *KdWUS*, and *KdWOX11* were preserved throughout plantlet development and in the adult shoot apical meristem. Ectopic co-expression *KdWUS*, in combination with *KdWOX11,* but not with *KdSTM*, was sufficient for shoot regeneration, revealing a previously unrecognized synergy between these two factors. Ectopic co-expression of the Arabidopsis *AtWUS* and *AtWOX11* orthologs also induced shoot regeneration in *K. daigremontiana*. Taken together, we described the meristem niche that gives rise to clonal plantlets and inferred that the rewriting of *WUS* and *WOX11* expression, rather than changes in the protein sequences, underpins the evolution towards the clone-forming growth habit in the *Kalanchoe* genus.

## Introduction

Totipotency, the potential of a single cell to develop into a complete organism, is largely restricted to the zygote and the earliest stage of embryogenesis in animal systems (Lu and Zhang, 2015). While some animal species can regenerate multiple body parts such as limbs (Haas and Whited, 2017), they cannot regenerate a full body from a single cell. In contrast, plant cells are totipotent, that is, each plant cell has the potential to regenerate into a full plant (Vasil and Vasil, 1972). The totipotent nature of plant cells has been utilized in plant genetic engineering, during which transgenic cells or tissues regenerate into an entire transgenic organism (Chen et al., 2022). Totipotency and its regulation are fundamental to the development of all multicellular organisms, with broad implications in both human health and plant biotechnology.

It is well-documented that protoplasts derived from fully differentiated cell types, such as mesophyll cells, can be totipotent if given the appropriate cell culture conditions (Vasil and Vasil, 1972). However, in general, plant cells are not spontaneously totipotent, that is, the ability of a plant cell to spontaneously develop into an entire organism is exceptionally rare (Hopp et al., 2022). Whole-plant regeneration typically requires cocktails of exogenous hormones (Ikeuchi et al., 2019). However, many plant varieties, including elite cultivars of major crops, are difficult to regenerate into whole plants in tissue culture (Yan et al., 2023), even with extensive optimization of hormone cocktails. As a result, the recalcitrance to regeneration has become a major bottleneck, slowing down both basic plant science research and biotechnology applications.

Recent advances established morphogenic regulators as powerful tools for facilitating plant transformation (Lowe et al., 2016; Debernardi et al., 2020; McFarland et al., 2023). However, the use of morphogenic regulators nonetheless requires hormone cocktails. Both the hormone conditions and the effectiveness of morphogenic regulators are highly species-dependent. For example, *BABYBOOM* (*BBM*) and *WUSCHEL* (*WUS*) have been successful in facilitating the transformation of grass species, but there are very few reports on their successful application for eudicot species. Unlocking totipotency from differentiated plant cells will expedite genetic engineering in crops and medicinal plants by addressing their recalcitrance to regeneration.

*Kalanchoe* is a genus of succulent plants that are common houseplants. Some species within the genus develop clonal plantlets from the crenulations along the edges of a leaf. The clonal plantlets were sometimes termed “foliar embryos”, and the crenulations were referred to as “sinus” in the literature (Sutherland, 1996). Each plantlet appears to develop from a meristem niche, presumably through somatic embryogenesis (Yarbrough, 1932). This peculiar mode of asexual reproduction makes *Kalanchoe* advantageous model organisms to study totipotency and its regulation. In addition, *Kalanchoe* species display a range of variations regarding clonal plantlet development, which can be categorized into constitutive, facultative, or non-clone-forming types (Rodewald et al., 2025). For example, *Kalanchoe daigremontiana* is a constitutive clone-forming species that continuously develops plantlets (Fig. 1a). Plantlets usually develop 2-4 pairs of leaves and a few adventitious roots from the stem before detaching from the mother plant, thereby becoming a new independent clonal offspring with complete shoot and root organs. In contrast, *K. marnieriana*, *K. fedtschenkoi*, and *K. pinnata* are examples of facultative clone-forming species that only produce clonal plantlets from detached leaves. Lastly, *K. blossfeldiana* and *K. tomentosa* are examples of non-clone-forming species, but they are otherwise similar to clone-forming species in terms of overall form and growth habit, including developing crenulated leaves. Recent phylogenetic analyses suggest a single evolutionary origin for clonal plantlet development within *Kalanchoe* (Rodewald et al., 2025), implying the same genetic mechanism is used for plantlet development across all clone-forming *Kalanchoe* species.

**Figure 1.**
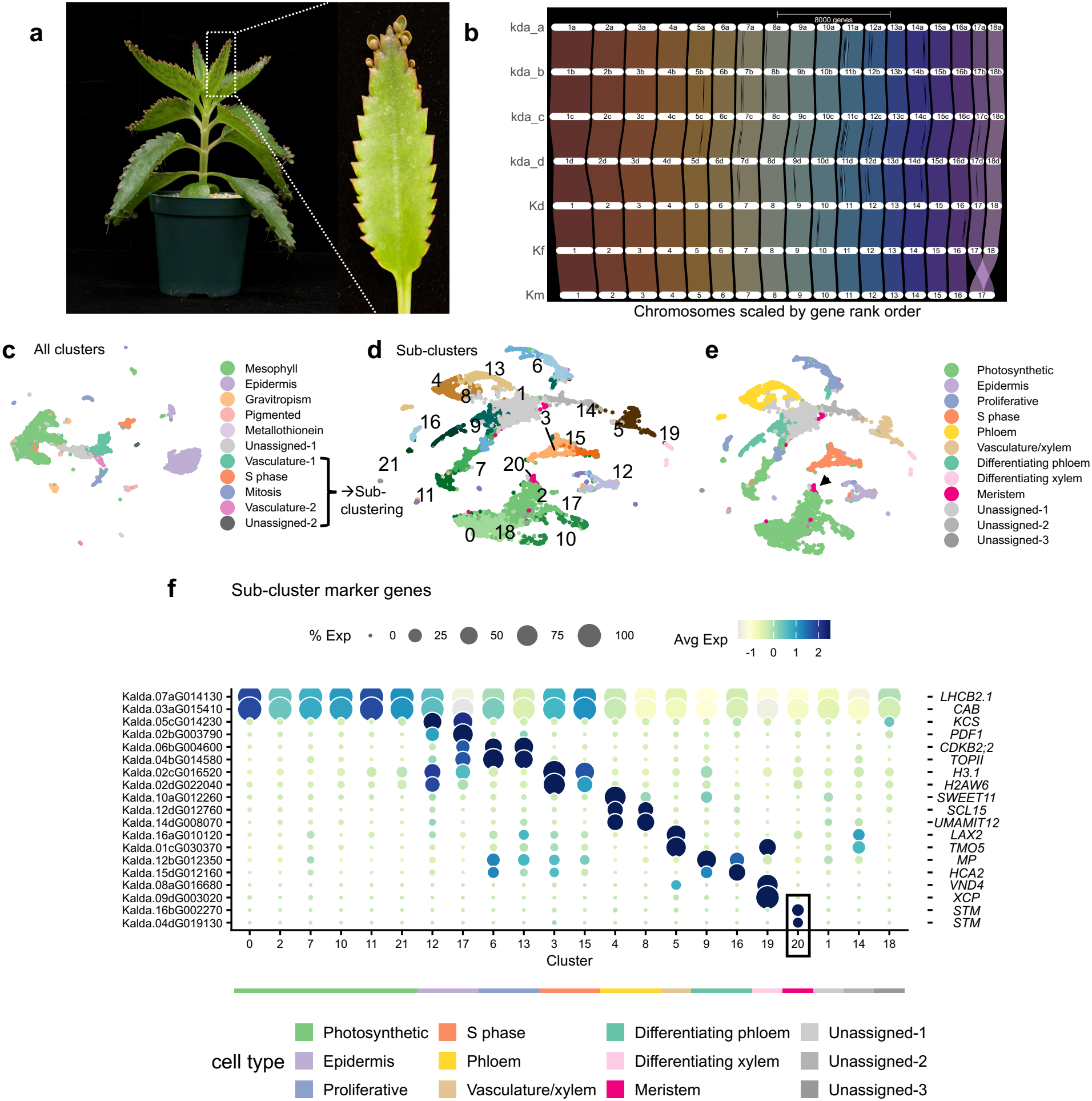
A single cell RNA-seq dataset of immature *Kalanchoe daigremontiana* leaves captures a meristem cell population. (a) The *K. daigremontiana* accession used in this study. White dashed box highlights a leaf. Clonal plantlets are visible along the edge of leaves. (b) Riparian plot showing synteny across *K. daigremontiana* haplotypes and various *Kalanchoe* species. kda_a/b/c/d refer to the four haplotypes of *K. daigremontiana* accession used in this study. Kd, Kf, and Km refer to the haploid assembly of *K. daigremontiana, K. fedtschenkoi*, and *K. marnieriana*, respectively (data from Meng et al., 2026). (c) Uniform Manifold Approximation and Projection (UMAP) of *K. daigremontiana* leaf protoplasts (*n* = 23,095 cells), color coded by cell types. Putative proliferative and vasculature cell clusters are subjected to sub-clustering to produce the UMAP visualization shown in (d). (d) UMAP of *K. daigremontiana* protoplasts belonging to putative proliferative cells, in addition to vasculature cell clusters (*n* = 5,830), color coded by cell clusters produced by sub-clustering analysis. (e) The same UMAP as in (d), but color coded by cell types. Arrow points to Cluster 20, the meristem cell cluster. (f) Gene expression heatmap of cell type marker genes used to annotate cell types for (e). Color scale shows the average scaled expression of each gene at each cell cluster. Dot size indicates the percentage of cells where a given gene is expressed. Color bar under the heatmap annotates the cell type for each cell cluster. Box highlights Cluster 20, which expresses *STM* orthologs. **Alt text**. (a) Green succulent plant against black backdrop. A close-up image of leaf is shown to the right. Small plantlets are visible along the leaf edges emerging from crenulations. (b) Graphics showing syntenic blocks as ribbons across different *Kalanchoe* species. (c) Scatter plot of many data points, each representing a cell. Data points are colored coded by cell type. (d) Scatter plot of many data points, each represented a cell in putative proliferative/vascular cells, color coded by cell cluster. (e) The same scatter plot as in (d) but color coded by cell types. (f) A heat map showing expression of marker genes.

It has been reported that embryogenesis marker *LEAFY COTYLEDON1* (*KdLEC1*) and shoot apical meristem (SAM) marker *SHOOT MERISTEMLESS* (*KdSTM*) are expressed during early plantlet development (Garcês et al., 2007). Therefore, both embryogenesis-related genes and SAM-related genes are believed to be involved in clonal plantlet development (Meng et al., 2026). Through anatomical observation, a putative meristem niche was reported more than nine decades ago (Yarbrough, 1932). However, the exact nature of the meristem niche has remained a longstanding mystery, and overall, our understanding of so called “foliar embryogenesis” is far from complete.

In this study, we produced high-quality genomic resources for *K. daigremontiana*, enabling transcriptomic profiling of early clonal plantlet development using single cell RNA sequencing (scRNA-seq). We identified cells from the scRNA-seq dataset corresponding to the meristem niche, which expressed *SHOOT MERISTEMLESS* (*KdSTM*) and *WUSCHEL* (*KdWUS*), as well as lateral root/regeneration marker *WUSCHEL-RELATED HOMEOBOX 11* (*KdWOX11*). RNA fluorescent *in situ* hybridization (RNA-FISH) revealed that the expression domains of *KdSTM*, *KdWUS*, and *KdWOX11* are preserved throughout plantlet development and in the adult SAM, and that the meristem niche is anatomically and functionally akin to an ectopic SAM. Unexpectedly, *KdWUS*, in combination with *KdWOX11* but not with *KdSTM*, was sufficient for shoot regeneration, revealing a previously unrecognized synergy between these two transcription factors (TFs). Lastly, ectopic co-expression of the Arabidopsis *WUS* and *WOX11* orthologs also induced shoot regeneration in *K. daigremontiana.* Taken together, we inferred *KdWOX11* to be a key factor in the SAM of *K. daigremontiana,* and that the evolution of plantlet development is fueled by the rewiring of *WUS* and *WOX11* expression, rather than the changes in their protein sequences.

## Materials and Methods

### Genome assembly and annotation

*Kalanchoe daigremontiana* clones were taken from a former coworker’s houseplant. *K. daigremontiana* were grown on lab light shelves in room temperature under 16-hr light/8-hr dark cycles. High molecular weight DNA was isolated from immature leaves using NucleoBond HMW DNA kit (TakaRa 740160.20). PacBio library preparation and sequencing were performed at the University of Minnesota Genome Center (Table S1). Sequencing reads were assembled using hifiasm (v0.19.9) (Cheng et al., 2024) yielding two “haplotypes” with assembly sizes that were double the expected haploid genome size. Aligning each “haplotype” to the publicly available chromosome-scale *K. laxiflora* (v3) assembly (JGI Genome ID 699) using minimap2 (v2.28) (Li, 2018) followed by visual inspection with D-GENIES (Cabanettes and Klopp, 2018) resolved the assemblies into four haplotypes, each ∼230-Mb in size. Quality control of the assembly was performed with Quast (v5.2.0, https://github.com/ablab/quast/releases/tag/quast_5.3.0) and BUSCO (v5.5.0) (Manni et al., 2021) (Table S2). Each haplotype was scaffolded into pseudo-chromosomes with RagTag (v2.0.1) (Alonge et al., 2022), using *K. laxiflora* (v3) assembly as a reference. The final assembly contains four haplotypes, each with 18 pseudo-chromosomes, consistent with results of chromosome counting.

### Chromosome counting

Root tips collected from *K. daigremontiana* plants were pretreated with nitrous oxide at 160 psi for 1 hr. After that, they were fixed in Carnoy’s fixative solution and stored at −20°C. Root tips were digested for 1 h at 37°C in a solution containing 4% cellulase (Yakult Pharmaceutical), 2% pectinase (Plant Media), and 2% pectolyase (Sigma Chemical). Chromosome spreads were prepared using the stirring method as previously described (Xin et al., 2020) and counterstained with DAPI in VectaShield antifade solution (Vector Laboratories). Chromosomes were counted from metaphase images taken with an Olympus BX51 microscope. Images were processed using ImageJ (Schneider et al., 2012).

### Genome annotation

The genome assembly was repeat masked by using a custom repeat library. To create the custom repeat library, repeats identified using RepeatModeler (v2.03) (Smit and Hubley, 2008) and protein-coding genes filtered out using ProtExcluder (v1.2) (Campbell et al., 2014). These repetitive sequences were combined with Viridiplantae repeats from RepBase (v20150807) (Bao et al., 2015) to generate the custom repeat library. The genome assembly was repeat-masked with the custom repeat library using RepeatMasker (v4.1.2-p1) (Smit et al., 2013) with the parameters -s -nolow -no_is -gff.

Total RNA from mature leaves, immature leaves, stems, roots, and immature plantlets was isolated using the Monarch Total RNA Kit (New England Biolans T2110S). Bulk RNA-seq library preparation and sequencing was performed by Azenta/Genewiz. RNA-seq libraries were processed for genome annotation by first cleaning with Cutadapt (v4.6) (Martin, 2011) using a minimum length of 100-nt and quality cutoff of 10 then aligning the cleaned reads to the respective genome using HISAT2 (2.2.1) (Kim et al., 2019) with a maximum intron size of 5-kb. The aligned RNA-seq reads were assembled using Stringtie (v2.2.1) (Kovaka et al., 2019) and transcripts less than 500-nt were removed.

The initial gene models were created using BRAKER2 (v2.1.6) (Hoff et al., 2019) using the soft-masked genome assembly and the aligned RNA-seq libraries as hints. The gene models were then refined using two rounds of PASA2 (v2.5.2) (Campbell et al., 2006) to create a working gene model set. High-confidence gene models were identified from each working gene model by filtering out gene models without expression evidence, or lack a Pfam domain match, or were a partial gene model or contained an interior stop codon. Functional annotations were assigned from the top significant hit of BLASTP (v2.12) (Camacho et al., 2009) searches against the TAIR (v10) (Lamesch et al., 2012) and Swiss-Prot Plant (release 2024_05) (The UniProt Consortium, 2025) databases or PfamScan (v1.6) (Finn et al., 2014) matches against Pfam (v37.0) (El-Gebali et al., 2019). Details of genome annotation metrics can be found in Tables S3-S7. Riparian plots were constructed using GENESPACE (v1.4) (Lovell et al., 2022).

### Protoplast isolation

Protoplast isolation were performed similar to (Li et al., 2026). Briefly, immature leaves (first pair of leaves from the shoot apex) were sliced thinly using a razor blade and transferred into 20 mL of the enzyme cocktail: 0.4 M sorbitol, 20 mM KCl, 20 mM MES, 2% (w/v) Cellulase Onozuka R-10, 0.3% (w/v) Macerozyme R-10, 0.1% (v/v) pectinase, 1 mM CaCl₂, 0.2% (v/v) 2-mercaptoethanol, and 0.1% (w/v) bovine serum albumin (BSA), adjusted to pH 5.7 and heated at 50°C for 10 minutes before cooling to room temperature. Two biological replicates were collected and processed at the same time. A protoplast resting solution was prepared with the same ingredients as the enzyme cocktail but without the enzymes. Leaf slices were vacuum infiltrated twice, for 10 min each. Following infiltration, the leaf slices were shaken at 80 rpm for 1 hr and 45 minutes. Subsequently, the mixture was shaken at 100 rpm for 5 minutes to facilitate protoplast release. The suspension was then filtered through a 100 µm filter. Filtrate was centrifuged at 200 × g for 5 minutes at 4°C, after which the pellet was gently resuspended in 2 mL of resting solution. The protoplasts were then subjected to OptiPrep density gradient purification. A working solution (WS) was prepared by dissolving 6 mg KCl per 1 mL of OptiPrep density medium. Three density layers (A, B, and C) were prepared. Layer A was produced by mixing 500 µL of WS with 2 mL of protoplast suspension by gentle pipetting. Layer B was prepared by combing 266 µL of WS with 1 mL of resting solution, Layer C consisted of 200 µL of resting solution. The layers were sequentially and carefully added into a 5 mL tube (A, followed by B and C) without disturbing interfaces. The gradient was centrifuged at 200 × g for 5 minutes at 4°C, allowing viable protoplasts to float to the top while debris settled at the bottom. The uppermost 200 µL fraction containing purified protoplasts was collected into a new tube. Protoplast viability and concentration were determined using fluorescein diacetate staining and hemocytometer counting.

### ScRNA-seq library construction

Approximately 34,200 cells, in addition to 2 μl of Sigma Protector RNase Inhibitor (SigmaAldrich, Cat. No. 3335402001), were input for each of two replicates into the Fluent Biosciences PIP-seq T20 3’ Single Cell RNA kit (v4.0Plus) (Clark et al., 2023). Libraries were constructed according to manufacturer recommendations. Sequencing was performed by the University of Minnesota Genomics Center (UMGC) on an Element Biosciences AVITI (San Diego, CA).

### ScRNA-seq data analysis

Sequencing reads were processed using pipseeker (v3.2.0) (Fluent BioSciences) which trimmed read two, generated a barcode whitelist, and prepared the reads for downstream analysis. Gene-barcode matrices were produced using STARsolo (v2.7.10b) (Kaminow et al., 2021) using the following options: --runThreadN 24 --alignIntronMax 5000 --soloBarcodeReadLength 0 --soloUMIlen 12 --soloCellFilter EmptyDrops_CR --soloFeatures GeneFull --soloMultiMappers EM, aligning to the reference genome. Gene-barcode matrices are analyzed with Seurat (v4) (Hao et al., 2021) for downstream analysis. Low-quality cells and suspected multiplets were removed using the distributions of UMI counts and detected genes. Biological replicates (Table S8) were integrated using the ‘IntegrateData()’ function in Seurat using the top 3,000 variable genes. Uniform manifold approximation and projection (UMAP) were performed after a principal component analysis (PCA) using the following parameters: dims = 1:30, min.dist = 0.001, repulsion.strength = 1, n.neighbors = 30, spread = 1. Clustering of cells was performed with a resolution of 0.5. Clusters expressing S phase and mitosis genes as well as vasculature clusters were re-scaled and re-clustered at a resolution of 1. Cell type annotation was performed using curated marker gene sets (Tables S9-S10).

### Phylogenetic analysis

Phylogenetic analysis of *LEC1*, *WUS/WOX* and *PLT/BBM* family proteins was performed using the blast-align-tree workflow (Sheppard et al., 2026) using the protein sequences of AtLEC1, KdWUS, AtWUS, KdWOX11, and AtWOX11, AtPLT1, and AtBBM as query sequences, the TAIR10 peptides (Berardini et al., 2015) and the *K. daigremontiana* peptides (this study) as databases. We used ggtree (Yu et al., 2017) to visualize the phylogenetic tree. Structural modeling of AtLEC1 and KdLEC1 proteins was performed using the AlphaFold web server (Abramson et al., 2024).

### RNA-FISH analysis

RNA-FISH was performed using the HCR Gold RNA-FISH Kit (Molecular Instruments). Leaf crenulations were excised with a 2-mm biopsy punch and vacuum-infiltrated with 4% paraformaldehyde in phosphate-buffered saline (PBS). Samples were fixed for 2–4 hrs and washed in PBS. Tissues were incubated sequentially in 10%, 20%, and 30% sucrose at 4°C and embedded in OCT embedding medium. Sections (12 µm) were made with a cryostat (CM1950, Leica Biosystems) and collected on poly-L-lysine-coated glass slides (Sigma-Aldrich). Sections were refixed in 4% paraformaldehyde for 15 min and dehydrated through an ethanol series. After permeabilization, sections were hybridized with oligo probes targeting *KdSTM* and either *KdWUS* or *KdWOX11* mRNA at 37°C for ∼20 hrs. Signals were amplified with fluorescently labeled HCR hairpins for ∼20 hrs at room temperature in the dark. Sections were washed four times for 15 min each in amplifier wash buffer. Sections were mounted in VectaShield antifade solution (Vector Laboratories) for imaging.

### Molecular Cloning

Molecular cloning was performing using plasmids derived from the Plant MoClo strategy (Chamness et al., 2023). *KdSTM*, *KdWOX11*, and *KdWUS* coding sequences from haplotype *b* were synthesized and cloned. Haplotype *b* was chosen since the *b* alleles were the most highly expressed in the scRNA-seq dataset. Coding sequences were inserted into modular plasmids using Gibson assembly cloning (New England Biolabs E5520). The modular plasmids were assembled using Golden Gate Assembly into the final T-DNA plasmid. The final T-DNA plasmids were transformed into *Agrobacterium tumefaciens* GV3101 *or Agrobacterium rhizogenes* K599. Plasmid maps are available (see Data Availability).

### Transformation of detached leaves and regeneration assays

A single colony of *Agrobacterium* carrying an expression construct was picked from agar plate and inoculated into 3 mL of LB medium containing the appropriate antibiotics. The liquid culture was grown at 28°C with shaking at 250 rpm overnight. Bacterial cells were collected by centrifugation at 5000 rpm (> 3000 g) for 20 min and resuspended in MMA buffer containing 10 mM MgCl_2_ ,10 mM MES (pH 5.7) and 100 µM acetosyringone. After incubation for at least 2 hrs, the bacterial suspension was adjusted to OD_600_ = 1.0. Healthy leaves of *K. daigremontiana* were cut at the petiole, and the cut ends were placed in the bacterial suspension. Leaves were vacuum infiltrated twice for 10 min each with slow vacuum release after each vacuum infiltration. After an additional 10 min incubation in the suspension, the cut ends were coated with bacteria from freshly grown bacterial lawns. Inoculated leaves were placed in petri dishes and kept moist with water. Shoot regeneration was assessed by counting the number of explants that produced at least one shoot at four weeks post inoculation. Shoot regeneration efficiency was calculated as (number of explants producing at least one shoot / total number of inoculated explants) × 100%. Seven treatments involving individual or combined expression of *KdSTM*, *KdWUS* and *KdWOX11* were tested in three independent experiments with 15 leaves in each experiment.

## Results

### A chromosome-scale, haplotype-phased genome assembly for *K. daigremontiana*

To enable genomic analyses, we sequenced and assembled a chromosome-scale, haplotype-phased genome assembly for *K. daigremontiana* using PacBio long-read DNA sequencing (Table S1). We resolved the contig level assembly into four haplotypes, reflecting the heterozygous tetraploid nature of our accession (Fig. 1a). The contig level assembly was highly contiguous (Table S2), with N50 contigs ranging from 9.9-Mb to 11.7-Mb across the four haplotypes. Benchmarking Universal Single Copy Orthologs (BUSCO) (Manni et al., 2021) analysis resulted in BUSCO scores ranging from 94.5% to 97.2% among the four haplotypes (Table S2). We scaffolded each haplotype into pseudo-chromosomes using RagTag (Alonge et al., 2022), producing 18 pseudo-chromosomes per haplotype, with assembly sizes ranging from 224.9-Mb to 227.4-Mb. The haploid chromosome number and ploidy level were consistent with chromosome counting results (Fig. S1). Of the total 72 pseudo-chromosomes, 53 had no gaps (Table S3), consisting of a single contig. Of the 19 pseudo-chromosomes that contained gaps, 16 contained only 1 gap (Table S3). The total assembly size was 902,929,412-bp, and more than 99.99% of the sequences were anchored onto pseudo-chromosomes. Genome annotation resulted in a total of 117,863 protein coding loci (Table S4, S5, S6), corresponding to ∼29,000 loci per haplotype. BUSCO analysis on the genome annotation returned similar completeness to the genomic sequence, and thus the vast majority of the genic space has been captured and annotated. Aligning RNA-seq reads to the reference genome resulted in alignment rates ranging from 94% to 98% (Table S7), indicating that the genome assembly was highly accurate. Recently, haploid reference genomes of a few clone-forming *Kalanchoe* species have become available (Meng et al., 2026). Synteny analysis (Lovell et al., 2022) with publicly available genome assemblies showed that all four haplotypes of *K. daigremontiana* were highly co-linear to each other and highly co-linear to other *Kalanchoe* species (Fig. 1b). Taken together, we have produced high-quality genomic resources for *K. daigremontiana*.

### Identification of a meristem niche using single cell RNA-seq

To investigate the early stage of clonal plantlet development at single cell resolution, we produced a single cell RNA-seq dataset of immature *K. daigremontiana* leaves using Illumina Single Cell 3’ RNA-seq technology (formerly Fluent BioScience PIPseq) (Clark et al., 2023). Immature leaves without any visible clones were sampled, aiming to capture plantlet development at a very early developmental stage. Two biological replicates were sequenced, resulting in 10,000-12,000 cells per library. The median UMI was ∼3,100 per cell, and the median genes detected was ∼3,000 genes per cell (Table S8; Fig. S2). Uniform manifold approximation and projection (UMAP) and unsupervised clustering resulted in 18 cell clusters (Fig. 1c, Fig. S3), with a clustering pattern highly similar between the two replicates (Fig. S3a). Mesophyll (marked by photosynthesis proteins) and epidermis (marked by cuticle wax biosynthetic genes) (Kim et al., 2021; Sun et al., 2026) were the most abundant cell types, accounting for 48% and 21% of the analyzed cells, respectively (Table S9, Fig. S3b). We expected the meristem niche, if present, would account for only a small fraction of cells, and therefore might not be recognized as a distinct cluster without clustering at a higher resolution.

To address this, we performed a sub-clustering analysis. We first identified putative proliferative cells (i.e., cell clusters expressing S phase and mitosis genes, Fig. S3b) (Demidov et al., 2005; Okada et al., 2005; Snustad et al., 1992; Vandepoele et al., 2002). To increase the chance of recovering the meristem niche, we also included vasculature cell clusters (Fig. S3b) (Miyashima et al., 2019; Müller et al., 2016; Robert et al., 2015; Smit et al., 2020; Yamaguchi et al., 2011; Zhang et al., 2021; Zhao et al., 2004), as it has been observed that the “foliar embryo” is connected to the vasculature (Yarbrough, 1932). We subjected the abovementioned clusters to sub-clustering with a higher resolution (Fig. 1d-e). Sub-clustering analysis resulted in 22 distinct cell clusters, among which we identified a putative meristem cell cluster (Cluster 20) expressing orthologs of *SHOOT MERISTEMLESS* (*KdSTM*) (Fig. 1e-f, Table S10) (Endrizzi et al., 1996). Cluster 20 contained 50 cells, accounting for ∼0.2% of the analyzed cells in this experiment.

### The meristem niche expresses orthologs of known stem cell regulators

We detected the expression of meristem factors *STM* (Endrizzi et al., 1996) and *WUS* (Laux et al., 1996), as well as lateral root development factor *WOX11* (Wan et al., 2023) in the meristem cell cluster (Fig.1f, Fig. 2, Fig. S4). In Arabidopsis, both *STM* and *WUS* are required for shoot apical meristem maintenance (Endrizzi et al., 1996; Somssich et al., 2016), whereas *WOX11* drives lateral root initiation in Arabidopsis (Liu et al., 2014) and crown root meristem establishment in rice (Zhou et al., 2017). Phylogenetic analysis using Arabidopsis and *K. daigremontiana WUS*/*WOX* family proteins showed that *K. daigremontiana* encodes five orthologs of *WUS* (Fig. S4), with two tandemly duplicated paralogs on haplotype *a*, and one each on the rest of the three haplotypes. Only the homologs on haplotypes *b*, *c*, and *d* were expressed (Fig. 2). *K. daigremontiana* encodes four orthologs (a single homolog on each haplotype) of *AtWOX11/12* (Fig. S4). For simplicity, the *K. daigremontiana* orthologs of *AtWOX11/12* are referred to as *KdWOX11*, instead of *KdWOX11/12*. *KdSTM* and *KdWUS* expression were highly specific to the meristem cell cluster (Cluster 20), although the percentage of cells expressing *KdWUS* was lower than that of *KdSTM* (Fig. 2). *KdWOX11* was highly expressed in Cluster 20, but it was also expressed in other cell clusters (Fig. 2). For *KdSTM*, *KdWUS*, and *KdWOX11*, protein sequences are similar among the different alleles. For functional analyses (see below), we used the homologs on haplotype *b*, as they were the most highly expressed allele in this dataset. A recent study suggested *ARABIDOPSIS THALIANA HOMEOBOX GENE 1* (*ATH1*) and *LOB DOMAIN-CONTAINING PROTEIN 19* (*LBD19*) homologs are involved in clonal plantlet development (Meng et al., 2026). Both classes of homologs were detected in Cluster 20 with varying levels of specificity (Fig. S5), where most were detected at 5% or less of the cells in Cluster 20.

**Figure 2.**
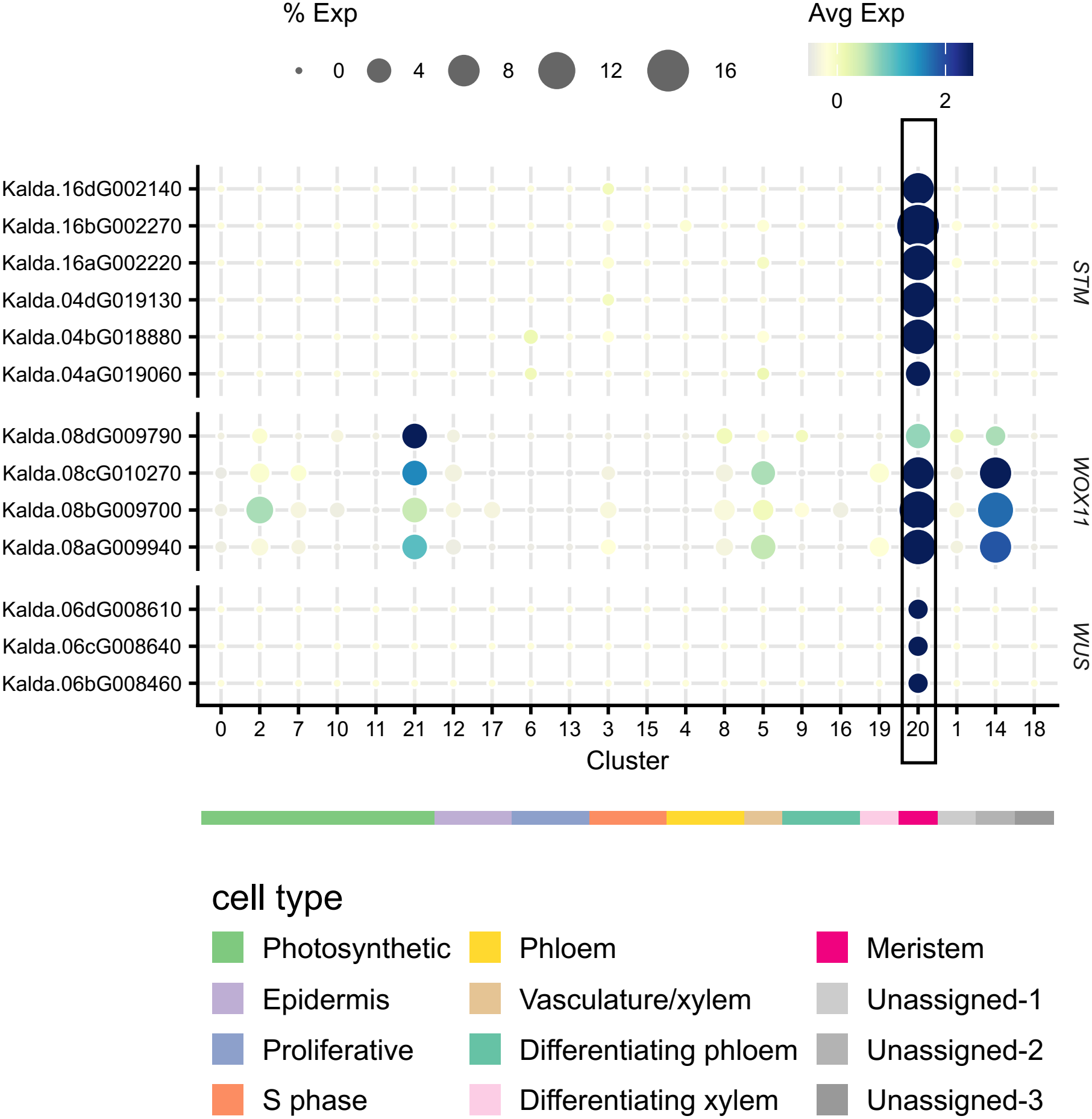
*KdSTM*, *KdWUS*, and *KdWOX11* orthologs are co-expressed in the meristematic cell population. Gene expression heatmap of *KdSTM*, *KdWUS*, and *KdWOX11* alleles across putative embryonic, proliferative, and/or meristematic cell clusters. Color scale shows the average scaled expression of each gene at each cell cluster. Dot size indicates the percentage of cells where a given gene is expressed. Color bar under the heatmap annotates the cell type for each cell cluster. Box highlights Cluster 20. **Alt text**. A heat map showing expression of *STM*, *WOX11*, and *WUS* orthologs.

In contrast to a previous study that reported the expression of the embryogenesis marker *KdLEC1* (Garcês et al., 2007), we did not detect its expression in our dataset, even though *LEC1* orthologs have been annotated in the genome (Fig. S6a). Garcês et al. also reported *K. daigremontiana* encodes a truncated LEC1 protein that is 144 residues (GenBank: ABG67973.1), compared to AtLEC1 that is 238 residues (Lotan et al., 1998). The truncated KdLEC1 protein was later inferred to be required for plantlet development (Garcês et al., 2014), reinforcing the notion that *LEC1* underlies the evolution of asexual reproduction in *Kalanchoe* (Garcês et al., 2007). However, the *K. daigremontiana* accession we used encodes full-length LEC1 proteins that are similar in size to AtLEC1 (Fig. S6b). Therefore, the reported roles of *KdLEC1* in plantlet development may have been overstated.

We reasoned that if early plantlet development is similar to embryogenesis, it would also express root apical meristem (RAM) markers, such as *PLETHORA1/2* (*PLT1/2*) (Aida et al., 2004; Galinha et al., 2007), in addition to SAM identity genes, since an embryo contains both a RAM and a SAM (West and Harada, 1993). Phylogenetic analysis revealed that *K. daigremontiana* encodes four orthologs (a single ortholog on each haplotype) of *AtPLT1*/2 and lacks a clear ortholog of *AtBBM* (Boutilier et al., 2002) (Fig. S7). None of the *PLT1/2* orthologs were expressed in our dataset (Fig. S7). Similarly, the orthologs of *WOX5* (Fig. S8), another marker of root stem cell identity (Sarkar et al., 2007; Shimotohno et al., 2018), were also not expressed in our dataset. The expression of both *AtPLT1* and *AtWOX5* are detected in the globular stage embryo in the quiescent center initials by single nuclei RNA-seq (Kao et al., 2021). Thus, we inferred that the early stages of plantlet development lack the transcriptional signature of a quiescent center despite the expression of *WOX11*, a factor associated with post-embryonic root (lateral root and crown root) development (Hu and Xu, 2016; Zhou et al., 2017), implying plantlet initiation is dissimilar to canonical zygotic embryogenesis.

### RNA-FISH analysis of *KdSTM*, *KdWUS*, and *KdWOX11* expression domains

We established an RNA-FISH protocol for *Kalanchoe*. Leaf crenulations were dissected using biopsy punchers and fixed. Fixed tissues were sectioned with a cryostat and permeabilized, after which the sections were hybridized with oligo probes against the mRNAs of interest. Oligo probes contain an extension that allows amplification with secondary probes that are conjugated with a fluorophore using hybridization chain reaction (Huang et al., 2023). We found a dome-like structure at the very early stage of clonal plantlet development (Fig. 3a-d, Fig. 4a-d). We referred to this developmental stage as the globular stage of plantlet development. Cells within the dome have dense cytoplasm and small vacuoles, indicative of undifferentiated cells. *KdSTM* mRNA was detected throughout the dome (Fig. 3b-c), with *KdWUS* mRNA restricted to the center of *STM* expression domain (Fig. 3b-d). In contrast, *KdWOX11* mRNA was detected at the periphery of *STM* expression domain, adjacent to maternal tissues (Fig. 4b-d). Based on these RNA-FISH results and our scRNA-seq dataset, we inferred that this dome-like structure is the meristem niche that gives rise to clonal plantlets, corresponding to Cluster 20 in the sub-clustering analysis (Fig. 1f and Fig. 2).

**Figure 3.**
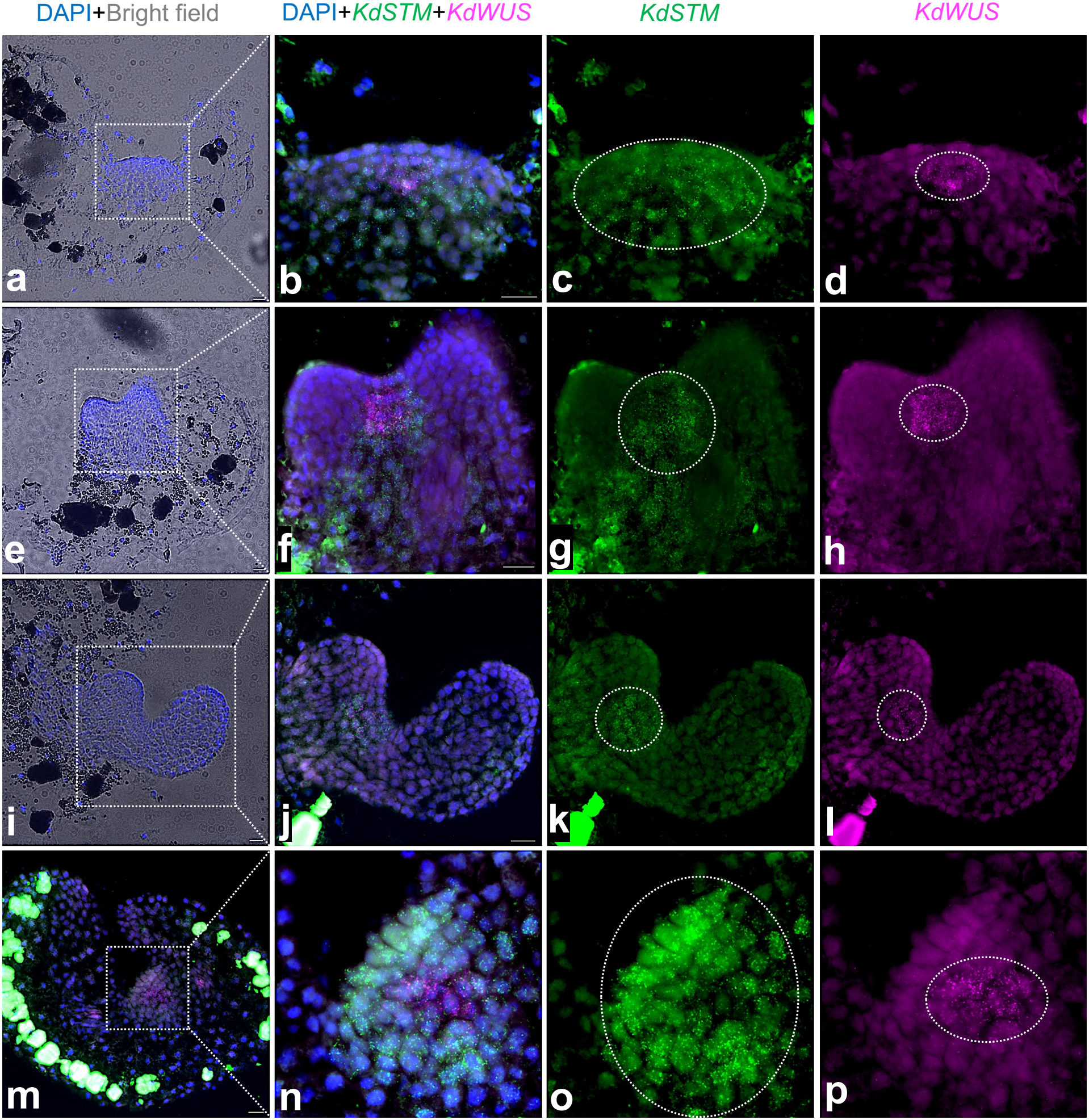
RNA-FISH of *KdSTM* and *KdWUS* during *K. daigremontiana* early clonal plantlet development. **(a–d)** Globular stage. **(e–h)** Heart-stage. **(i–l)** Late-heart stage. **(m–p)** first leaf differentiation stage. **a)**, **e** and **i** show merged bright field and DAPI stained nuclei images of cryosectioned meristem niches. **m** shows a low magnification merged fluorescence image of DAPI, *KdSTM*, and *KdWUS* signals. **b**, **f**, **j**, and **n** show merged fluorescence images. **c**, **g**, **k**, and **o** showed *KdSTM* signal (green). **d**, **h**, **l**, and **p** show *KdWUS* signal (magenta). White dashed boxes indicate regions enlarged in the corresponding RNA-FISH images. White dashed circles mark the main *KdSTM and KdWUS* enriched regions. Scale bars, 20 μm. **Alt text**. Microscope images of leaf crenulations, where the meristem niche is, across globular, heart, late-heart, and first leaf differentiation stages. Nuclei are stained blue. *STM* mRNAs are green. *WUS* mRNAs are magenta.

**Figure 4.**
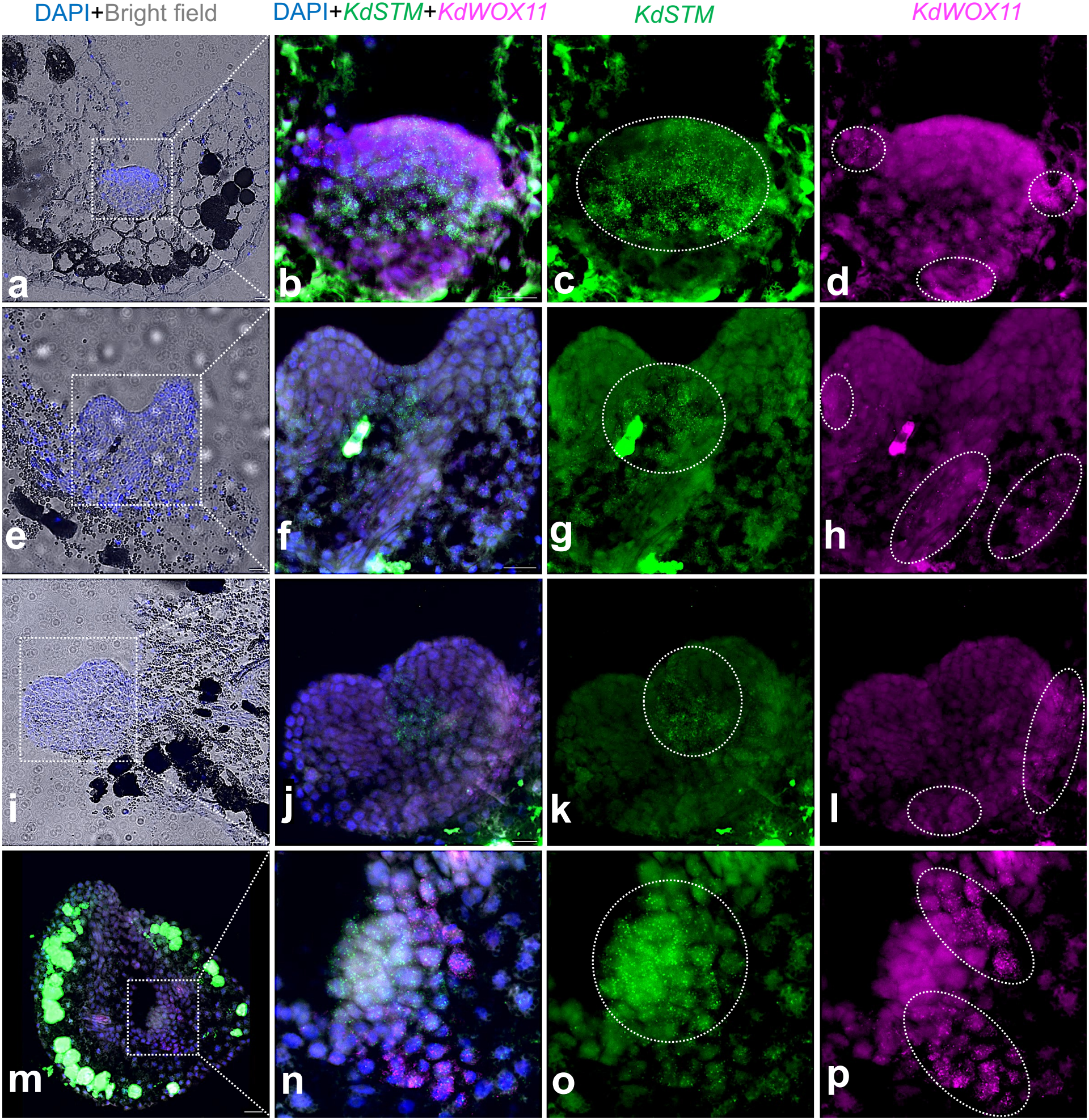
RNA-FISH of *KdSTM* and *KdWOX11* during *K. daigremontiana* clonal plantlet development. **(a–d)** Globular stage. **(e–h)** Heart-stage. **(i–l)** Late-heart stage. **(m–p)** first leaf differentiation stage. **a**, **e** and **i** showed merged bright field and DAPI stained nuclei images of cryosectioned meristem niches. **m** show a low magnification merged fluorescence image of DAPI, *KdSTM*, and *KdWOX11* signals. **b**, **f**, **j**, and **n** show merged fluorescence images. **c**, **g**, **k**, and **o** showed *KdSTM* signal (green). **d**, **h**, **l**, and **p** show *KdWOX11* signal (magenta). White dashed boxes indicate regions enlarged in the corresponding RNA-FISH images. White dashed circles mark the main *KdSTM and KdWOX11* enriched regions. Scale bars, 20 μm. **Alt text**. Microscope images of leaf crenulations, where the meristem niche is, across globular, heart, late-heart, and first leaf differentiation stages. Nuclei are stained blue. *STM* mRNAs are green. *WOX11* mRNAs are magenta.

We followed the expression domains of *KdSTM*, *KdWUS*, and *KdWOX11* through a developmental time course. At the heart stage, in which leaf primordia were forming, *KdSTM* mRNA was detected in the meristem between the two leaf primordia, with *KdWUS* mRNA restricted to the center of the *KdSTM* expression domain (Fig. 3e–h). This pattern was maintained at the late heart stage as the leaf primordia enlarged (Fig. 3i–l). *KdWOX11* mRNA was detected at the periphery of the *KdSTM* expression domain at both stages (Fig. 4e–l). At the first leaf differentiation stage, *KdSTM* mRNA remained in the meristem between the developing leaves, and *KdWUS* mRNA remained at center of the *KdSTM* expression domain (Fig. 3m–p). *KdWOX11* mRNA remained at the periphery of the *KdSTM* expression domain (Fig. 4m–p). These results showed that *KdWUS* and *KdWOX11* maintained their central and peripheral expression patterns relative to *KdSTM* throughout early plantlet development (Fig. 5a). We next examined whether the same expression pattern was present in the adult SAM. *KdSTM* mRNA was detected broadly at the SAM, and *KdWUS* mRNA was detected at the center of this region (Fig. 5b). In contrast, *KdWOX11* mRNA was detected at the periphery of the *KdSTM* expression domain (Fig. 5c), which was unexpected, as *WOX11* mRNA has not been detected in the SAM of other plant species. Taken together, the meristem niche of clonal plantlets and the adult SAM showed similar expression patterns of these three TFs.

**Figure 5.**
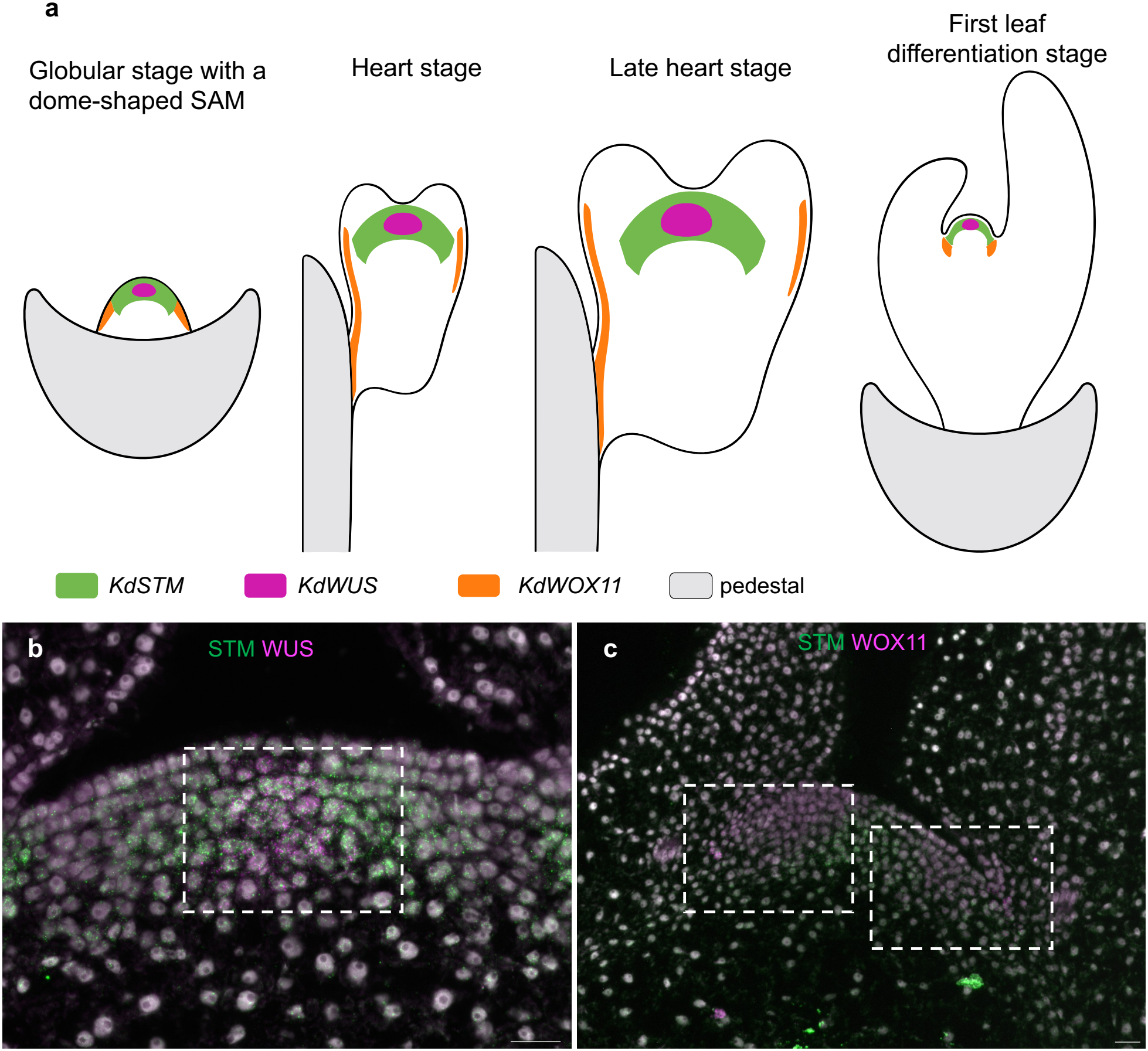
Expression domains of *KdSTM*, *KdWUS*, and *KdWOX11* are preserved in the adult shoot apical meristem. (a) Scheme showing the expression domains of *KdSTM*, *KdWUS*, and *KdWOX11* during early stages of clonal plantlet development. Green: *KdSTM* expression domain. Magenta: *KdWUS* expression domain. Orange: *KdWOX11* expression domain. Grey: the pedestal. (b) RNA-FISH of *KdSTM* (green) and *KdWUS* (magenta) at the shoot apical meristem. Nuclei are stained with DAPI. White box highlights the *WUS* expression domain within the *STM* expression domain. (c) RNA-FISH of *KdSTM* (green) and *KdWOX11* (magenta) at the shoot apical meristem. Nuclei are stained with DAPI. White box highlights the *WOX11* expression domains at the periphery of the *STM* expression domain. Scale bars, 20 μm. **Alt text.** (a) Scheme showing the expression domains of *KdSTM*, *KdWUS*, and *KdWOX11* during early stages of clonal plantlet development. Green: *KdSTM* expression domain. Magenta: *KdWUS* expression domain. Orange: *KdWOX11* expression domain. Grey: the pedestal. (b) Microscope images of shoot apical meristem. *STM* mRNAs are green. *WUS* mRNAs are magenta. (c) Microscope images of shoot apical meristem. *STM* mRNAs are green. *WOX11* mRNAs are magenta.

### A regeneration assay using detached leaves as a model revealed a previously unrecognized synergy between *WUS* and *WOX11*

Given their expression in the meristem cell cluster in the single cell RNA-seq dataset, we tested if the combination of *KdSTM*, *KdWUS*, and/or *KdWOX11* is sufficient to drive whole-plant or shoot regeneration without exogenous hormones (Fig. 6a). T-DNA plasmids encoding the abovementioned TFs were transformed into agrobacterium. Leaves detached at the petiole were used as a platform to test regeneration efficiency. We infiltrated agrobacterium into the detached end of leaves and placed the infiltrated leaves in petri dishes containing water without any growth media or hormones. The co-ectopic expression of *KdSTM*, *KdWUS*, and *KdWOX11* led to efficient regeneration without exogenous hormones, when the transgenes were delivered with the root-inducing agrobacterium strain K599 (Fig. 6b, SWW treatment). Each explant produced multiple shoots. The regenerated shoots were disorganized, likely due to ectopic expression of developmental regulators being tested. Unexpectedly, the combination of *KdWUS* and *KdWOX11* also led to efficient regeneration using K599 (Fig. 6b, WW treatment). Given the co-overexpression of *STM* and *WUS* is sufficient for ectopic shoot development in Arabidopsis (Gallois et al., 2002), it is therefore surprising that the combination of *KdWUS* and *KdWOX11*, but not *KdSTM*, drove regeneration in *Kalanchoe*. Omitting either *KdWUS* or *KdWOX11* or expressing any one of the three TFs alone, could not induce shoot regeneration, and the transformants reverted to the default ‘rooty’ morphology induced by K599 (Fig. 6b, SWO, SWU, and all three single gene treatments). We quantified shoot regeneration in three independent experiments with 15 leaves per treatment. The mean shoot regeneration frequencies were 91.1 % for WW and 86.7 % for SWW (Fig. 6c). Since *WUS* and *WOX11* operate in different tissues in other plant species (shoot and root, respectively), the unexpected synergy between these two TFs may be a unique regulatory interaction among clone-forming *Kalanchoe* species. Delivering the same transgenes using the fully disarmed GV3101 strain resulted in no shoot or root regeneration for all constructs tested. Therefore, we inferred that the natural root-inducing pathology of K599 (Mankin et al., 2007) fulfilled the roles of yet unidentified endogenous pro-regeneration factors critical for efficient, hormone-free regeneration. Since the root-induing pathology of K599 is due to auxin biosynthetic genes on its Ri plasmid (Offringa et al., 1986), we reasoned that the crenulations along leaf edges are likely auxin maxima or are active in auxin signaling. Lastly, the SWW and WW constructs with K599 strain did not induce regeneration in other plant species such as *Nicotiana benthamiana* using the same transformation method.

**Figure 6.**
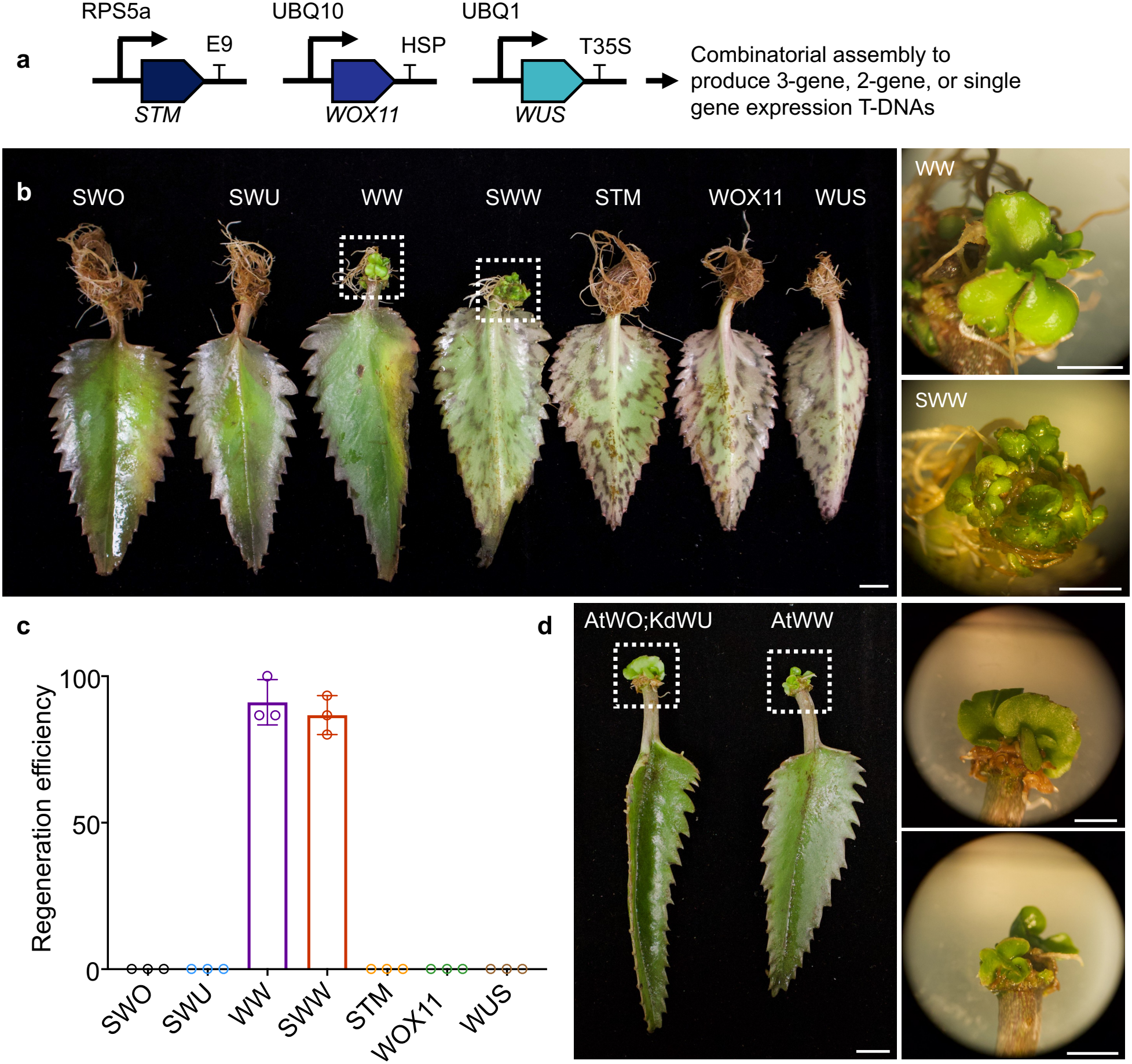
Ectopic expression of *KdWOX11* with *KdWUS* is sufficient to induce *de novo* shoot regeneration. (a) Scheme of ectopic expression constructs used in this study. RPS5a, UBQ10, and UBQ1 are promoter sequences from Arabidopsis. ‘T’ refers to terminators. (b) Photo of representative explants expressing different combinations of *KdSTM*, *KdWUS*, and/or *KdWOX11*. White boxes highlight regenerated shoots, close-up images of which are shown at the right. SWO: *KdSTM+KdWOX11*; SWU: *KdSTM+KdWUS*; WW: *KdWOX11+KdWUS*; SWW: *KdSTM+KdWUS+KdWOX11*. (c) Bar plot showing shoot regeneration frequencies of the seven treatments shown in (b). Bar heights represent mean regeneration frequencies. Error bars represent standard deviations. (d) Photo of representative explants expressing the combination of *AtWOX11* and *KdWUS* (AtWO;KdWU) or *AtWOX11* and *AtWUS* (AtWW). White boxes highlight regenerated shoots, close-up images of which are shown at the right. For (b) and (d), scale bars are 1 cm. For close-up images, scale bars are 0.5 cm. **Alt text.** (a) Scheme of ectopic expression constructs used in this study. RPS5a, UBQ10, and UBQ1 are promoter sequences from Arabidopsis. ‘T’ refers to terminators. (b) Photo of explants regenerating either roots or shoots. For explants regenerating shoots, close-up images are shown on the right. (c) Bar plot showing regeneration frequences, with WW and SWW treatments having the highest. (b) Photo of explants regenerating shoots.

We next tested whether the Arabidopsis orthologs of *WUS* and *WOX11* could also induce shoot regeneration in *K. daigremontiana*. Similar to the WW treatment, co-expression of *AtWOX11* with either *AtWUS* or *KdWUS* led to shoot regeneration in leaves (Fig. 6d). The shoot regeneration frequencies were 61.5% and 50.0% for these two combinations respectively. Although the efficiency was lower with the Arabidopsis orthologs (*AtWOX11* and/or *AtWUS*), these results suggested that the rewiring of expression pattern, rather than changes in protein sequence, is the major driver underlying plantlet development in *Kalanchoe*.

## Discussion

In 1932, the putative meristem niche that gives rise to clonal plantlets in *Kalanchoe* was reported (Yarbrough, 1932). Here, we characterized early plantlet development of *K. daigremontiana* using scRNA-seq and identified cells in the dataset (Cluster 20) corresponding to the meristem niche (Fig. 1c-f). The meristem niche was marked by *KdSTM* and *KdWUS*, which are associated with the SAM in other plant species. We also detected the expression of *KdWOX11*, which is predominantly associated with post-embryonic root development in other plant species (Hu and Xu, 2016; Liu et al., 2014; Zhou et al., 2017). Using RNA-FISH, we showed that *KdSTM* is expressed throughout the meristem niche, whereas *KdWUS* expression is restricted to the center of *KdSTM* expression domain (Fig. 3). The patterning of *KdSTM* and *KdWUS* expression domain is identical to the patterns in the SAM of other plant species, in which *WUS* is expressed in the organizing center of the SAM (Yadav et al., 2011). In contrast, *KdWOX11* was expressed at the periphery of *KdSTM* expression domain, adjacent to maternal tissues (Fig. 4). Moreover, the *KdWOX11* expression domain is not a special feature of plantlet initiation, as the expression domain of *KdWOX11* is preserved in the adult SAM as well (Fig. 5c). We also noted that the meristem niche produces leaves (Fig. 3-4) without producing a hypocotyl or radicle. The plantlets develop multiple adventitious roots later in development, and thus the root system is adventitious in nature rather than embryonic. Therefore, we inferred that the meristem niche for plantlet development is anatomically and functionally equivalent to an ectopic SAM.

We did not detect the expression of *KdLEC1* (Garcês et al., 2007) in our dataset, even though it has been annotated in the genome (Fig. S6a). The same study reported that the suppression of *KdSTM*, but not *KdLEC1*, by RNAi resulted in complete inhibition of plantlet development (Garcês et al., 2007). We did, however, detect ortholog of genes required for embryo root/axis development in Arabidopsis, such as *LIKE-AUX* (*LAX*), *MONOPTEROS* (*MP*), and *TARGET OF MONOPTEROS 5* (*TMO5*) (Fig. 1f) (Robert et al., 2015; Schlereth et al., 2010). Since we did not detect the expression of quiescent center markers *PLT1/2* (Fig. S7) or *WOX5* (Fig. S8), nor did we observe anatomical structures that can be recognized as a radicle during early plantlet development (Fig. 3-4), we interpret that the abovementioned factors (*LAX*, *MP*, and *TMO5*) are involved in the developing vasculature, similar to their functions in the shoot apex (Ruonala et al., 2017). We inferred that the involvement of embryogenesis-related program is not supported by our data, at least at the developmental stages studied in this study. As a result, we refrain from using terms such as somatic embryogenesis and cotyledons when describing plantlet development, despite superficial similarities.

A recent study suggested *LBD19* and *ATH1* homologs are involved in plantlet initiation, as ectopic expression of *LBD19* or *ATH1* improved *de novo* shoot organogenesis in Arabidopsis (Meng et al., 2026). We showed that both *LBD19* and *ATH1* homologs are predominantly specific to the meristem niche (Fig. S5), supporting their relevance in plantlet initiation. The co-expression of *LBD19* and *ATH1* homologs with *KdSTM*, *KdWUS*, and *KdWOX11* in the meristem niche suggest that these TFs may function in a gene regulatory network. However, it remains unclear whether *LBD19* and *ATH1* homologs function upstream or downstream of *KdSTM*, *KdWUS*, and *KdWOX11.* The improvement of *de novo* shoot organogenesis via *LBD19* and *ATH1* homologs nonetheless requires exogenous hormones (Meng et al., 2026), and thus they are not sufficient for hormone-free *de novo* shoot regeneration, unlike the combination of *KdWUS* and *KdWOX11* (Fig. 6).

We uncovered an unexpected synergy between *KdWUS* and *KdWOX11* in driving shoot regeneration in detached *K. daigremontiana* leaves, as *WOX11* is predominantly associated with post-embryonic root development in both dicots (Hu and Xu, 2016; Liu et al., 2014) and monocots (Zhou et al., 2017). There are virtually no other examples of *WOX11/12* playing a role in the SAM across plant species [for a recent review, see (Zhu et al., 2026)], until very recently a study showed that CRISPR-based activation of *WUS* and *WOX11* is sufficient for hormone-free shoot regeneration in poplar but not in other species tested in the study (Ramasamy et al., 2026). However, poplar is not closely related to *Kalanchoe*, as they last shared a common ancestor more than 110 million years ago (Kumar et al., 2017). Together with the observation that ectopic expression of *KdWUS* and *KdWOX11* could not support shoot regeneration in *N. benthamiana,* but ectopic expression of *AtWUS* and *AtWOX11* could induce shoot regeneration in *K. daigremontiana* (Fig. 6d), we inferred that the synergy between *WOX11* and *WUS* is likely a lineage-specific innovation in *Kalanchoe*, rather than a conserved feature. In Arabidopsis, *AtWOX13* inhibits the expression of *AtWUS* and promotes non-meristematic cell fate (Ogura et al., 2023). In contrast, it is unlikely that *KdWUS* and *KdWOX11* activate each other, as ectopic expression of either one alone cannot induce shoot regeneration (Fig. 6b). Thus, we inferred that their combined regulon is required, in which each TF alone activates a complementary gene regulatory network, and when combined, promote *de novo* shoot organogenesis. While the expression domains of *KdWUS* and *KdWOX11* do not overlap (Fig. 3-5), WUS protein is cell-to-cell mobile (Yadav et al., 2011), and thus it is possible that WUS and WOX11 proteins function in the same cells during plantlet initiation and shoot regeneration. Since *AtWUS* and *AtWOX11* also induced hormone-free shoot regeneration (Fig. 6d), we infer that the rewiring of *WUS* and *WOX11* expression patterns, rather than changes in the coding sequences, underpins the evolution towards clone-forming habit in *Kalanchoe*. Lastly, we believe the genomics and single cell transcriptomics datasets presented in this study will be a valuable resource for mining new regulators that can expedite plant transformation/regeneration for biotechnological applications (see Data Availability).

## Author contributions

C.L. designed experiments and supervised the study. H.X. and C.L. performed experiments and analyses. S.P. perform analyses and assisted with omics data management. J.C.W. produced scRNA-seq libraries. J.P.H. performed genome annotation. C.R.B. secured funding and provided supervision. C.L. and H.X. wrote the manuscript with input from all authors.

## Acknowledgements

We thank Yanting Li for assistance in molecular cloning. We thank Brieanne Vaillancourt for assistance in data management. We thank Kathrine Mailloux for tissue collection and high molecular DNA isolation. We thank Sophia Jones for tissue collection and plant care. We thank Keira Mchugh for assistance in RNA isolation. We thank Anne-Frances Jarrell for providing *K. daigremontiana* clones and assistance in RNA isolation. High molecular weight DNA and single cell RNA-seq libraries were sequenced at the University of Minnesota Genome Center. Bulk RNA-seq libraries were sequenced by Azenta/Genewiz.

